# PCP-driven convergent flows break morphological symmetry in zebrafish embryonic explants

**DOI:** 10.64898/2026.12.07.771974

**Authors:** Bijoy Daga, Alice C. Yuen, Dillan Saunders, Tom W. Hiscock, Benjamin Steventon

**Author notes:** equal contribution (Bijoy Daga, Alice C. Yuen).

## Abstract

Gastrulation requires the coordination of a diverse set of cell behaviors that together generate tissue-level flows to initiate anterior-posterior (AP) axis elongation. Whether the observed tissue flows are robust to embryo geometry and alteration in mechanical constraints remains unknown. We use zebrafish whole-blastoderm explants, or ‘pescoids’, as they can break morphological symmetry to elongate along a rudimentary AP axis. Here, by developing a three-dimensional (3D) active fluid model of pescoid morphogenesis, we predict that PCP-oriented active stresses generate tissue-scale flows that are sufficient to drive morphological symmetry breaking *in silico*. To test this prediction, we developed a 3D particle image velocimetry analysis (PIV) and pseudotrack pipeline for light sheet imaging datasets. Under normal conditions, we observed a stereotypical transition in flow architecture at the onset of elongation, including convergence within the pescoid body and outward flow towards the elongating tip. Upon PCP inhibition, these features became spatially disordered, with flow trajectories retaining motility but showing reduced local alignment between neighbors. Together, our data support a model in which PCP promotes robust pescoid elongation primarily by coordinating local cell movements into coherent tissue-scale flows. This suggests that a reduced set of active mechanical inputs is sufficient to generate coherent morphogenetic flows important to break morphological symmetry under altered tissue geometry and boundary conditions.

## Introduction

During embryonic development, tissue morphogenesis involves groups of cells coordinating locally and moving cohesively, generating macroscopically visible tissue-level flows. Such morphogenetic flows are important in gastrulation, shaping embryonic structure and guiding body axis elongation throughout development (Alert & Trepat, 2020; Fulton et al., 2022; Wopat et al., 2025). Recent studies have demonstrated that these coordinated tissue-level movements are regulated by an interplay of factors that link known genetic regulators with tissue geometry and mechanical properties of tissues (Lawton et al., 2013; Mongera et al., 2018; Parada et al., 2022; Petridou et al., 2019, 2021; Serra et al., 2023; Voiculescu et al., 2007).

The quantitative properties and large-scale structure of these cellular flows have been characterized by combining high-resolution live imaging techniques with particle image velocimetry (PIV). Measured flow velocities can then be compared to *in silico* predictions and *in vivo* perturbations to explain how molecular and/or mechanical regulators coordinately reshape these tissue-scale flows. Such an approach has proven successful in determining the key morphogenetic factors that coordinate gastrulation movements *in vivo* (Chuai et al., 2023; Serra et al., 2023; Serrano Nájera et al., 2025; Wopat et al., 2025), as well as generating the symmetry-breaking flows present during gastruloid morphogenesis *ex vivo* (Gsell et al., 2025). However, previous approaches have focused on two-dimensional (2D) tissue flows, either by examining tissues that are effectively flat (like the gastrulating amniote embryo) or by restricting the imaging and/or analysis to a single plane. Characterizing global flow architectures in fully 3D contexts remains challenging.

Here, we focus on the inherently three-dimensional (3D) morphogenesis of zebrafish embryonic explants, seeking to understand how molecular regulators known to be involved in gastrulation *in vivo* can organize 3D symmetry breaking flows in an altered geometry *ex vivo*. Across a range of species, *in vitro* cultures of embryonic cell aggregates and embryonic explants have been shown to recapitulate aspects of gastrulation and exhibit a remarkable ability to self-organize and undergo symmetry breaking, axial elongation, and spatial patterning (Bozhkova et al., 1994; Cheng et al., 2023; Devillers, 1947; Fulton et al., 2020; Green et al., 1992; Gsell et al., 2025; Jovanic et al., 2025; Kostomarova, 1969; Oppenheimer, 1947; Schauer et al., 2020, 2024; Trinkaus, 1963; Tung & Tung, 1945; Williams & Solnica-Krezel, 2020). The ease of manipulating tissue geometry with *in vitro* systems allows us to ask whether known mechanisms of morphogenesis operating in vivo are robust to changes in tissue geometry, or display plasticity in their outcome (Serrano Nájera et al., 2026). Zebrafish whole-blastoderm explants, also known as ‘pescoids’, are generated from zebrafish embryos at the 256-cell stage by removing the chorion and yolk (Cheng et al., 2023; Fulton et al., 2020; Jovanic et al., 2025; Schauer et al., 2020, 2024; Williams & Solnica-Krezel, 2020). Removal of the yolk alters the mechanical and geometrical boundaries of the embryo, resulting in an initial geometry that is approximately spherical and thus inherently 3D. The transparency and simplified geometry of pescoids allow us to (1) analyze high-resolution live imaging output using 3D PIV, and (2) conduct experimental perturbations that enable targeted manipulation of specific signaling pathways to map signaling activity onto distinct quantifiable changes in flow architecture.

A crucial molecular regulator of gastrulation movements across species is the Planar Cell Polarity (PCP) signaling pathway, which regulates the collective cell movements that drive convergence-extension (summarized for vertebrates in Solnica-Krezel, 2005). Previous work has identified PCP-driven convergence-extension as a key morphogenetic process that is involved in pescoid elongation (Fulton et al., 2020; Schauer et al., 2020). Indeed, pescoids generated from PCP-deficient maternal-zygotic mutants for Wnt/PCP component, *fz7a/b*, failed to break morphological symmetry (Schauer et al., 2020). Furthermore, we have previously used the dominant-negative dishevelled mRNA construct, DEP+, to block PCP signaling activity in pescoids and showed that expression of PCP components is downstream of Nodal activity (Fulton et al., 2020). Together, this presents a mechanism by which asymmetric Nodal activity leads to a domain of active PCP-driven cell movements, which elongate the pescoid via convergence-extension. However, it is not clear whether and/or how PCP-driven convergence is sufficient to drive pescoid elongation, since cells in the embryo require other mechanical inputs to complete gastrulation (Bruce, 2016). We aim to understand how pescoids undergo morphogenesis and axial elongation with a simplified geometry and using a reduced set of mechanical regulators.

A major challenge in understanding morphogenesis is that, owing to the counterintuitive properties of viscous tissue flows, the connection between mechanical inputs (e.g. active forces within tissues) and the resulting tissue flow is not readily apparent. This is already evident in 2D tissue flows, such as those observed in the gastrulating amniote embryo, and the connection becomes even more difficult to discern in 3D tissues, such as the pescoids considered here. To address this challenge, we have developed tools to: (1) predict tissue-scale flows in 3D using an active fluid model of morphogenesis *in silico*, and (2) measure tissue-scale flows in 3D using high-resolution light sheet imaging data of morphogenesis. Our theoretical models predicted that convergent active stresses are sufficient to break morphological symmetry, with a hyperbolic stagnation point resulting in a combination of inward cell flows together with elongation at the pescoid tip. To examine whether these predicted flows are present in the pescoid, we developed an analysis pipeline to conduct 3D PIV on our light sheet imaging datasets. Our pipeline generated pseudotracks to summarize local vector fields over time and represent flow direction for ease of visualization and quantification. Under normal conditions, we observed hyperbolic flows and convergence-extension movements in pescoids at the onset of elongation. This stereotypical flow is compromised upon PCP inhibition, resulting in stunted elongation. Using pseudotrack speed and local alignment as proxies for cell motility and coherence with neighbors, respectively, we found that PCP inhibition significantly reduced local coherence in tissue flows, while motility is maintained at similar levels to control. This suggests that PCP contributes to pescoid elongation by coordinating local tissue flows, rather than as an active driver of motility, and that such ordered flows are important for the process of morphogenesis in this alternative embryo geometry.

## Results

### 3D active fluid model predicts that convergent forces are sufficient to break morphological symmetry *in silico*

Pescoids are initially approximately spherical but, from around 5 hours post-culture (hpc), begin to protrude into a teardrop shape and elongate (Figure 1A) (Fulton et al., 2020; Schauer et al., 2020). This morphological transition takes place despite the absence of the embryonic yolk and YSL and, therefore, in a mechanical environment that differs substantially from that of the intact embryo.

**Figure 1.**
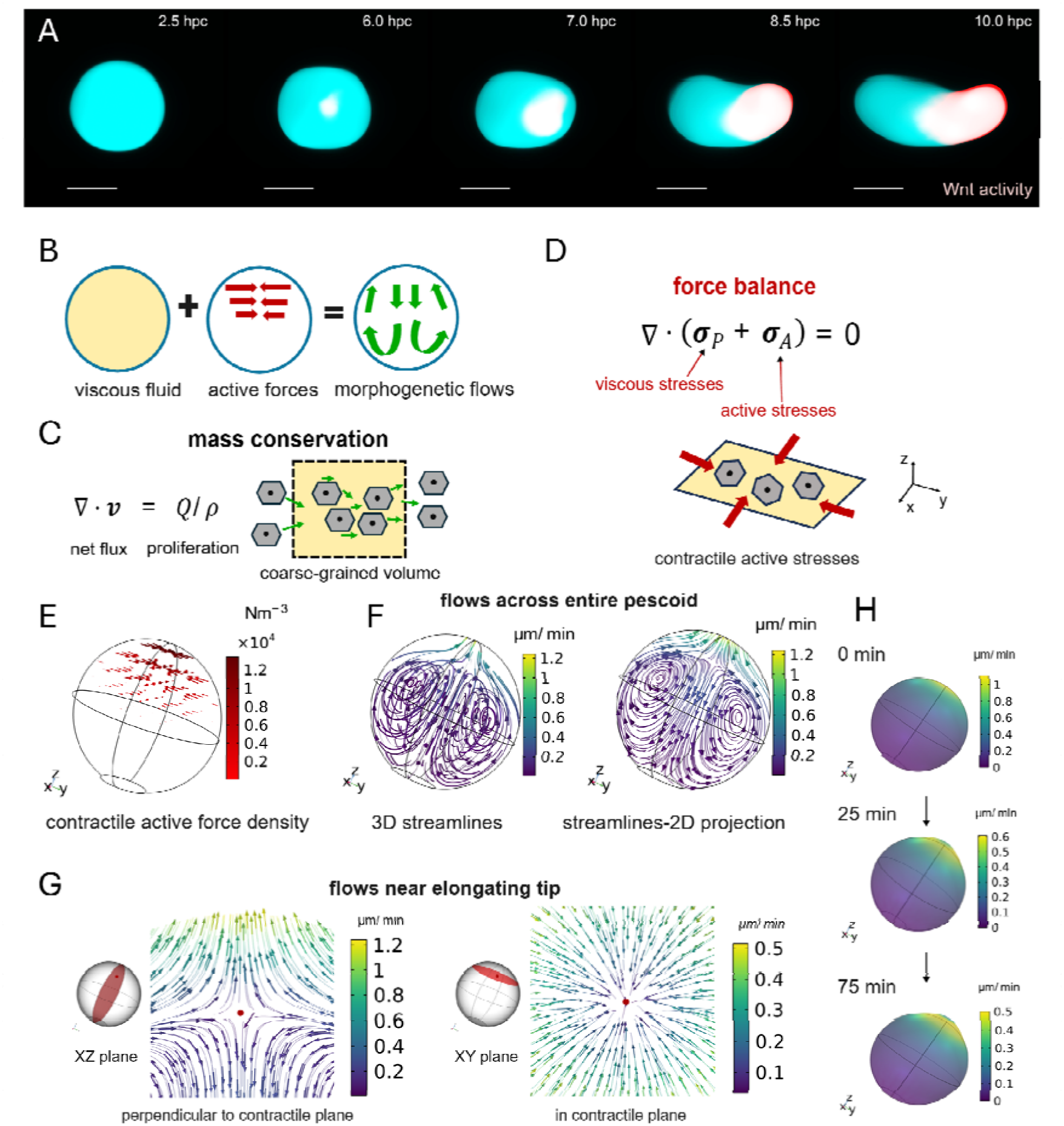
3D Mathematical model predicts that planar convergent forces are sufficient to break morphological symmetry. 1A. Montage showing Z-projected and median-filtered light sheet data of pescoid elongating over time (cyan), overlaid with domain of Wnt activity (red). 1B. Illustration of pescoids as an incompressible, highly viscous tissue, together with spatially distributed active stresses, generating the morphogenetic flows. 1C. Schematic illustrating mass conservation within a coarse-grained tissue volume. 1D. Representation of the force-balance condition in a coarse-grained tissue volume, showing the balance between viscous stresses and contractile active stresses. 1E. Spatial distribution of the contractile force density, generated by the contractile active stresses for the chosen parameter values: G=1.5 Pa, Γ=100 pN/µm, µ=1000 Pa.s, d=0.2 and a=200 µm. 1F. Three-dimensional streamlines and their corresponding two-dimensional projection perpendicular to the contractile plane, for the same parameter values as used in Figure 1E. 1G. Characterization of the flows near the elongating tip: Along the plane perpendicular to the contractile forces, the flow shows an outward component in the direction of elongation and an inward component in the opposite direction. These opposing flow regions are separated by a saddle point, where the velocity vanishes. 1H. Time evolution of the tissue deformation obtained from the moving mesh formalism. All parameters are identical to the stationary simulations in Figure 1E-1H. The simulation thus demonstrates morphogenesis in pescoids arising due to PCP-driven contractile stresses.

**Supplementary Figure 1.**
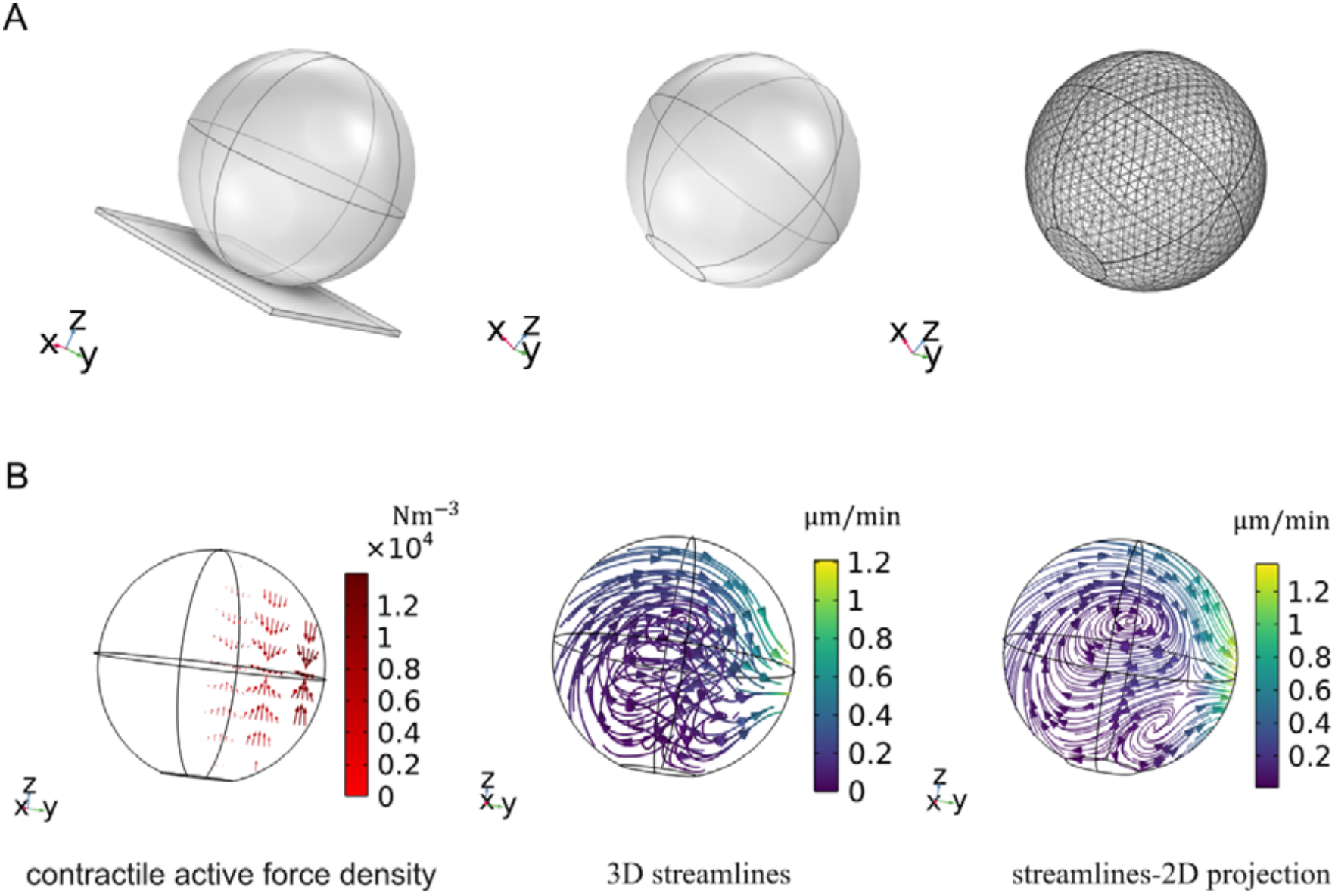
*In silico* pescoid geometry and boundary conditions. A. Illustration showing the computational construction of pescoid geometry using COMSOL. A sphere is assumed to intersect a planar surface representing the contact region between the pescoid and the imaging well pocket. The intersecting surfaces are then subtracted to obtain the final pescoid geometry. B. Qualitative flow patterns are preserved when varying the location of the active stress region relative to the contact region (compare with Figure 1F). Near the elongating tip, simulations predict the same pattern of converging flows in the contractile plane, together with diverging inward/outward flows perpendicular to this plane, with a similar predicted rate of pescoid elongation rate to Figure 1. Apart from the location of active stress region, all model parameters are kept identical to those used in Figure 1.

Like many tissues undergoing morphogenesis, pescoids display many characteristics of active fluids: they lack a rigid structure, continuously deforming while undergoing collective cell rearrangements; generate stresses internally, for example, via actomyosin contraction; and exhibit large-scale tissue flows. Indeed, collective cell movements in various tissues have been previously compared to viscous fluids, involving processes such as cell rearrangements, cell spreading (Morita et al., 2017; Petridou et al., 2019, 2021); cell division (Ranft et al., 2010); and contraction and elongation (Banavar et al., 2021; Parada et al., 2022; Pinheiro et al., 2022; Saadaoui et al., 2020; Serra et al., 2023; Voiculescu et al., 2007). Our challenge here, however, is that it can be counterintuitive to predict how a given spatial distribution and orientation of active cellular stresses in the tissue (i.e. underlying morphogenetic forces) leads to a particular pattern of collective cell flows (i.e. morphogenetic movements). Consequently, previous studies have turned to *in silico* modeling to connect morphogenetic forces to morphogenetic flows, using coarse-grained continuum models of tissues as highly viscous fluids subject to internally generated and spatially distributed active stresses (Gsell et al., 2025; Parada et al., 2022; Petridou et al., 2019; Saadaoui et al., 2020; Serra et al., 2023). Here, we take a similar approach but now extend these active fluid models to 3D tissues to allow us to understand the inherently 3D morphogenesis involved in pescoid elongation.

We make the following assumptions in our theoretical model (Figure 1B-1D): (1) We approximate the physical behavior of the pescoid bulk as a highly viscous fluid, with viscosity in the range of 500-1000 Pa.s (measured in zebrafish embryos at comparable stages to pescoid elongation (Morita et al., 2017; Petridou et al., 2021). As argued previously, this high viscosity means that inertial forces can be neglected since the timescale of tissue deformation is much slower than the viscous relaxation timescale (Gsell et al., 2025; Parada et al., 2022; Petridou et al., 2019; Saadaoui et al., 2020; Serra et al., 2023). We model the effect of the enveloping layer, which is retained on the pescoid surface, as having an effective surface tension of magnitude in the range off 100-200 pN/μm, based on experimental characterization for the zebrafish embryo at similar stages (Morita et al., 2017). (3) We assume that there are planar polarized active stresses within a localized region of the pescoid, representing the actomyosin-mediated tension at cell interfaces, downstream of localized Nodal activity (see Supplementary Text). We consider the magnitude of the maximum active stresses G to be in the range of 1-2 pN/μm^2^, corresponding to forces of approximately 100-200 pN over a typical cell-sized area (assuming a cell diameter of 10 μm). (4) We focus on the initial tissue flows at the onset of morphological symmetry breaking, thus motivating an approximately spherical geometry with a radius of 200 μm. We further allow the pescoid boundary to continuously deform as a result of internally generated active forces and flows.

These assumptions lead to a system of coupled partial differential equations (PDEs) describing the predicted 3D flow patterns within the pescoid, with two governing equations: mass conservation (Figure 1C, note here we assume that cell growth is negligible (Kane, 1998), and balance between active contractile forces and passive viscous forces (Figure 1D). This is effectively a Stokes flow problem, but with extra terms for the active stresses, and operating with a free boundary subject to surface tension. We solve these equations numerically in COMSOL Multiphysics using the weak form, where the governing equations and boundary conditions are expressed in variational form and discretized using the finite element method (see Supplementary Text Section 1). The resulting velocity fields can then be plotted directly on a grid, or visualized at large length-scales using streamline representations, which more readily capture 3D structure. To model the process of pescoid elongation, we adopt a moving-mesh framework whereby the mesh boundary is updated according to the instantaneously computed velocity fields (see Supplementary Text Section 2).

Using this approach, and with the aforementioned estimates of parameter values, we predict that a localized region of contractile active forces is sufficient to drive pescoid elongation (Figure 1E). Moreover, we find that the predicted rate of elongation is of a similar order of magnitude (∼1 μm/min) to previous experimental measurements (Schauer et al., 2020). Rather than being confined just to the elongating tip, there are highly structured and non-trivial collective flows associated with the morphogenesis of the pescoid (Figure 1F-1G). This includes radially symmetric convergence of cells within the contractile plane, leading to a region of slow cell movement near a hyperbolic stagnation point (Figure 1H). Perpendicular to this plane, we observe flows emanating outward towards the boundary that is responsible for elongation, as well as flows that are oriented inwards and towards the center of the pescoid that are predicted to drive cell internalization (Figure 1H). Together, these lead to a coordinated 3D flow pattern of radial convergence in the plane of contraction (Figure 1F), inward/outward flows away from this plane, and accompanying (albeit weak) circulating flows across larger length-scales (Figure 1G).

Taken together, our 3D active fluid model with experimentally informed biophysical parameters predicts that localized planar contractile stresses are sufficient to break symmetry of an initially spherical tissue and drive resulting tissue elongation. Next, we sought to directly compare the predicted 3D flow patterns to experimental measurements of tissue flow from live imaging datasets of pescoids undergoing morphogenesis.

### Developing 3D PIV-pseudotrack pipeline for analyzing tissue flows

To robustly capture and analyze tissue flows in three dimensions, we developed a custom pipeline combining Viventis LS2 light sheet imaging with 3D PIV analysis (Figure 2A). Using pescoids generated from 256-cell stage transgenic zebrafish embryos carrying the fluorescent nuclear reporter, H2B:GFP, we first acquired 3D image stacks at 5-minute intervals from the onset of elongation at 5 hpc. We fused our dual-view image stacks and further compressed the files into HDF5 format, before implementing QuickPIV in 3D to infer flow direction in three dimensions (Pereyra et al., 2021). Since pescoids undergo frequent rotations over the course of imaging, we registered the resulting vectors using the Kabsch algorithm to remove the global transformations common to all vectors, thereby extracting the true morphogenetic flows. To combat the challenge of quantifying and analyzing large number of vectors generated from each time-lapse movie, while maintaining robustness to noise and enabling field-level interpretation, we used the vectors to construct ‘pseudotracks’. A pseudotrack describes the trajectory of a point through the vector fields over the imaging time course. At each frame, the next part of the trajectory is determined by interpolating the magnitude and direction of adjacent vectors. Pseudotracks, therefore, provide a smoothed representation of the vectors through time and allows the visualization of global flow (Figure 2B).

**Figure 2.**
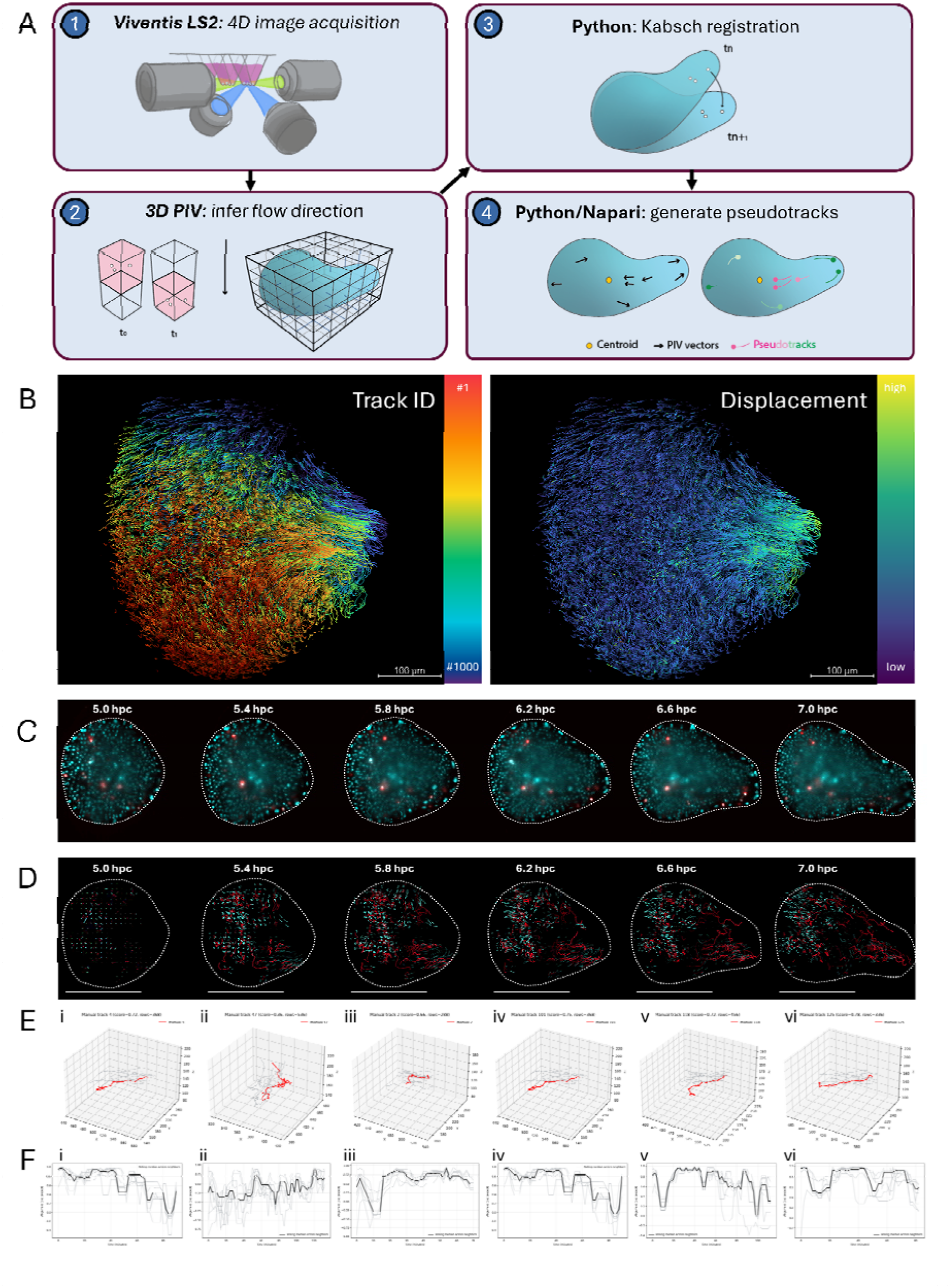
Pipeline for analyzing tissue flow in three dimensions. 2A. Schematic showing image acquisition and analysis pipeline. 2B. Representative 3D PIV-pseudotracks for a single pescoid undergoing elongation. Pseudotracks are color-coded for (A) track number, and (B) displacement from previous timepoint. Scale bars are 250 μm. 2C. Time series montage of a pescoid with 32-cell stage mosaic labelling of nuclei with H2B:Cherry mRNA (red) in H2B:GFP reporter line background. Scale bars are 250 μm. 2D. Manual tracks (red) and pseudotracks (cyan) generated for the pescoid from Figure 2C. Scale bars are 250 μm. 2E. Examples of manual tracks (red) and selected neighboring pseudotracks (grey). 2F. Alignment plots corresponding to tracks in Figure 2E, where alignment score is calculated as dot products between manual track and pseudotrack pairs (light grey lines) and the average value across neighbors is shown with the black line.

To validate the accuracy of the pseudotracks in representing 3D tissue flows, we microinjected H2B:GFP zebrafish embryos at the 32-cell stage with H2B:Cherry mRNA to sparsely label nuclei in red (Figure 2C). This allowed us to both generate pseudotracks from the H2B:GFP channel and to manually track the sparsely labelled H2B:Cherry-positive nuclei (Figure 2D, cyan and red tracks, respectively) and therefore compare the alignment of the real and flow-representing tracks. To compare the track direction and shape, we automated selection of six to ten closest surrounding pseudotracks for each of the 127 manual tracks. We observed good alignment between the tracks by visual inspection (Figure 2E, examples of manual tracks in red and the selected pseudotracks in grey). Calculating the dot product of each manual track and their neighboring pseudotracks, we generated alignment plots to demonstrate how closely aligned each manual track is to their corresponding pseudotrack neighbors across the time-lapse (Figure 2F, alignment plots corresponding to manual track examples in Figure 2E). We found that alignment is higher, and therefore more accurate, for tracks that move larger distances across time, while a small proportion of tracks that have lower alignment reflected a population of noisy tracks that remained close to their starting positions throughout the time course. Altogether, this showed that our light sheet imaging and 3D PIV-pseudotrack pipeline captures well tissue-level cohesive flows across time in 3D.

### Late-emerging convergence-extension flows perturbed upon inhibiting PCP pathway activity

To better understand how tissue flow architecture may change in the lead-up to pescoid elongation, we generated pescoids from the transgenic zebrafish line, H2B:GFP, and focused on analyzing tissue flow dynamics (Figure 3). To investigate whether there are observable, characteristic flow patterns that precede morphological symmetry breaking, we visually inspected pseudotracks in each pescoid for changes across time in velocity and in radial alignment. We used radial alignment as a proxy for quantifying the proportion and location of inward and outward flows. Radial alignment is the alignment in flow direction in relation to the centroid of all pseudotrack spots at the first time point (Figure 3A), where +1 represents vectors that are pointing radially away from the centroid (Figure 3A, green arrows; -1 represents vectors that are pointing towards the centroid (Figure 3A, pink arrows); and 0 represents vectors that are pointing neither away nor towards the centroid but are instead circumferential in direction (Figure 3A, white arrows).

**Figure 3.**
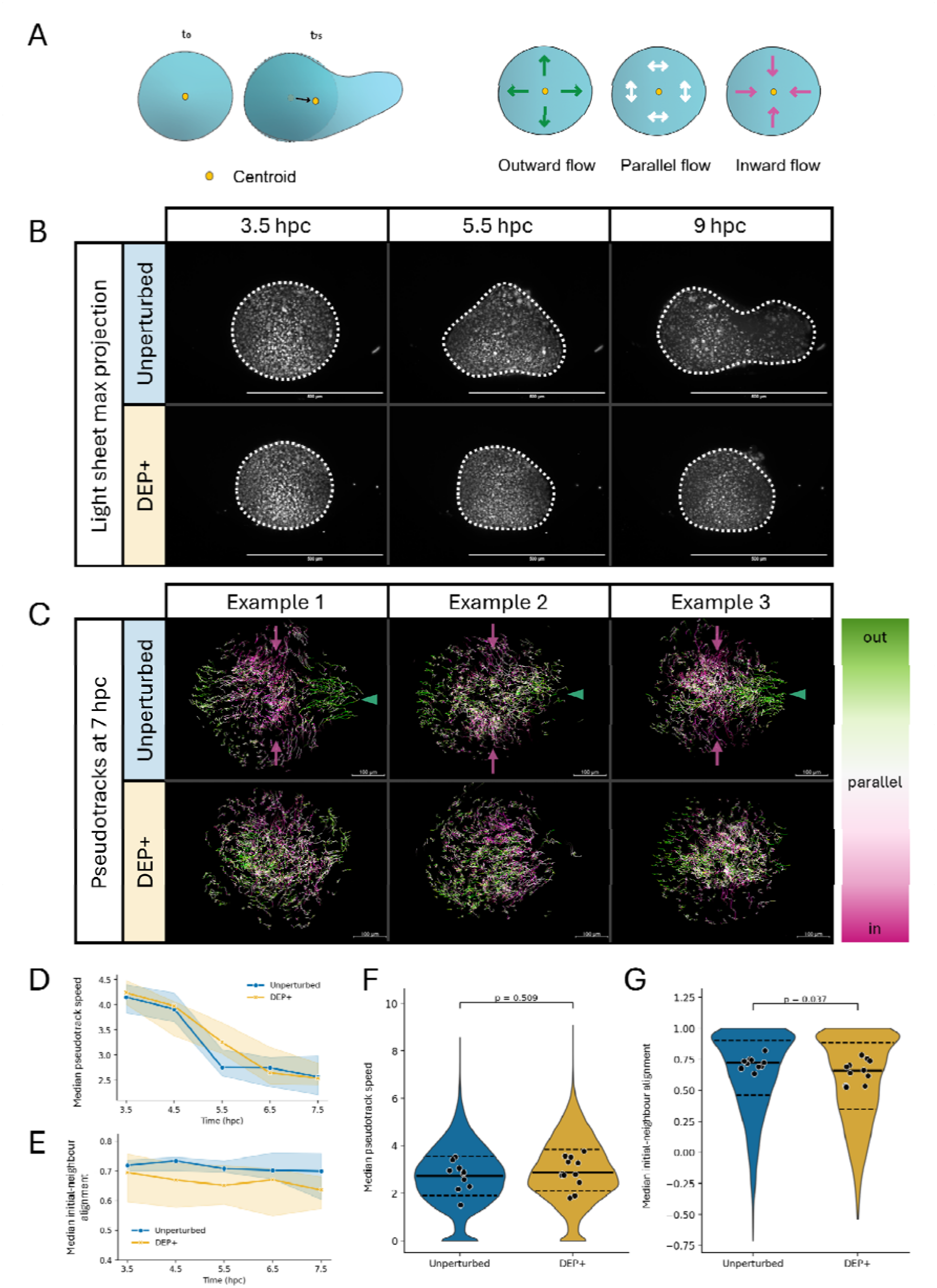
Perturbation of PCP activity reduces local coherence in tissue flows. 3A. Schematic showing how centroid positions and pseudotrack flow directions are defined. 3B. Representative maximum projections of unperturbed and PCP-inhibited pescoids image stacks at specific time points. Dashed lines outline the shape of pescoids. Scale bar is 500 μm. 3C. Three examples of pseudotracks under each condition, showing how radial alignment changes for each seed from the start of imaging to 7 hpc. Pink arrows indicate inward flow. Green arrowhead indicates outward flow at the elongating tip. Scale bar is 100 μm. 3D. Time course of median pseudotrack speed for unperturbed and PCP-inhibited pescoids. Shading show interquartile range. 3E. Time course of median pseudotrack alignment for unperturbed and PCP-inhibited pescoids. Shading show interquartile range. 3F. Distribution of per-pescoid median pseudotrack speed (dots) and all values across pescoids (violin) under each condition between 5.5 hpc and 6.5 hpc. Solid line indicates median speed of all pseudotracks across pescoids; dashed lines indicate interquartile range. 3G. Distribution of per-pescoid median pseudotrack-pair alignment (dots) and all values across pescoids (violin) under each condition between 5.5 hpc and 6.5 hpc. Solid line indicates median pseudotrack-pair alignment

Morphologically, the pescoid begins to lose its approximately spherical shape and form a distinct protrusion by 5.5 hpc; this protrusion typically continues to extend into the elongating tip that becomes well-established and maintained in a sausage shape by 9 hpc (Figure 3B, N=10/10 pescoids; Movie 1). Color-coding pseudotracks by radial alignment values over time, we observed erratic pseudotrack movements that are not distinctly cohesive on a large scale between 3.5 hpc to 5.5 hpc, when the pescoid is still relatively spherical (Figure 3C, n=92,311 pseudotracks; Movie 2). However, as the pescoid begins to elongate between 5.5 hpc to 7 hpc, we observed the emergence of collective, directional tissue flows, establishing characteristic inward and outward flow domains. Similar to the bifurcation in tissue flow predicted by our mathematical model, we observed highly directional outward flows towards the elongating tip (Figure 3C, green arrowhead; Movie 2), as well as convergence in a contractile plane (Figure 3C, pink arrows; Movie 2). Our model also predicted inward flows towards the center of the pescoid near the elongating tip. While such flow was not readily visualized by the pseudotrack, we report occasional observation in our other analyses of such internalizing cell flows distinctly moving from the tip to the center during pescoid elongation (Supplementary Movie 1). Together, our experimental data contain key features that are consistent with predictions derived from our mathematical model and demonstrates that the pescoids undergo a transition from a disordered to ordered flow architecture as morphological symmetry is broken.

To test our model prediction that this flow transition is sufficient to drive morphological symmetry breaking in pescoids, we targeted the PCP signaling pathway. We disrupted PCP signaling activity by microinjecting the dominant-negative dishevelled mRNA construct, DEP+, at the one-cell stage embryo, then explanted as usual at the 256-cell stage and examined the flow architecture in these pescoids. Compared to unperturbed pescoids, PCP inhibition led to increased incidence of stunted and/or delayed elongation (Figure 3B; Movie 3). By 9 hpc, only 3 of 12 pescoids were visibly elongated, whereas the remainder either showed no elongation or developed a small, pointed protrusion that failed to extend further and, in some cases, subsequently retracted (Figure 3B; Movie 3). We observed no clear establishment of flow domains at the onset of elongation (Figure 3C; n=91,628 pseudotracks; Movie 4).

We reasoned that the altered flow architecture could be due to PCP inhibition impacting cell motility itself, or perturbing coherence of cell flows during convergence-extension, leading to stunted elongation. Therefore, we binned pseudotrack measurements into hourly intervals and examined pseudotrack speed, as well as average alignment score for a random subset of 50 seeding pseudotracks and their eight closest neighbors, as proxies for altered cell motility and local tissue coherence, respectively, in the hours leading up to and during elongation (Figure 3D-3G). Interestingly, the average speed of pseudotrack of unperturbed pescoids decreases in the early hours leading up to elongation at 5.5 hpc, plateauing thereafter; whereas, upon PCP perturbation, the average pseudotrack speed drops at a slower rate and reaches a plateau with an hour delay (Figure 3D). Between 5.5 hpc and 6.6 hpc, the median speed of pseudotrack is maintained in the PCP-inhibited pescoids compared to unperturbed pescoids (Figure 3F, p=0.509). However, the median local alignment score for all neighboring pseudotrack-pairs averaged within each pescoid is significantly lowered upon PCP perturbation (Figure 3G, p=0.037; n=3,914 pairs for unperturbed pescoids; n=4,697 pairs for PCP-inhibited pescoids). These data suggest that PCP acts primarily to coordinate direction and local coherence of tissue flows, rather than simply increasing the overall cell motility during elongation. Altogether, our experimental data are consistent with our model prediction that time-sensitive coordination of tissue flow is key to robust elongation.

## Discussion

A key focus of this study is how active, spatially organized mechanical inputs within a 3D tissue is translated into emergent collective flows that lead to morphological symmetry breaking. Here, we combined 3D mathematical modelling with volumetric measurements of tissue-scale movement to investigate this unresolved relationship using zebrafish whole-blastoderm explants. Our active viscous fluid model predicted that spatially localized convergent active stresses are sufficient to transform an initially approximately spherical tissue into an elongated form, while generating a recognizable 3D flow architecture. To experimentally test these predictions, we developed a PIV pipeline for 4D image stacks, allowing collective tissue flows to be quantified without performing cell segmentation and tracking. At the onset of elongation, the measured velocity fields reproduced the key features predicted by the model, most notably localized convergence in the main body, together with outward flow towards the protruding tip. Other predicted features, including internalizing flows and weaker recirculating components, were less readily observed through our pseudotrack analysis. Inhibition of PCP signaling activity disrupted the coordination of these flows and reduced robust elongation. While this perturbation does not establish that PCP directly generates the active stress distribution that our mathematical model parametrized, our observations are consistent with the hypothesis that PCP-dependent coordination contributes to the robust establishment of a 3D flow architecture that produces and maintains elongation.

Previous quantitative studies have provided detailed descriptions of cell movements during zebrafish gastrulation. Movements of multiple germ layers have been 3D reconstructed using whole-embryo light sheet imaging and automated cell dynamics analysis, revealing how local cell behaviors contribute to tissue organization across the embryo (Shah et al., 2019). Studies using pescoids have further demonstrated that these tissues can break morphological symmetry, generate patterned germ layers and elongate in the absence of the yolk, and that PCP-dependent morphogenesis influences organization of signaling domains (Fulton et al., 2020; Schauer et al., 2020, 2024). Here, we established a set-up for quantifying and physically interpreting the full 3D flow field to directly connect a theoretical distribution of activity to experimentally measured tissue movement; our method does not require inferring mechanisms principally from endpoint shape or selected cell trajectories. We also add to existing 3D PIV methods by building into our pipeline a means for registering moving and deforming tissues, as well as quantifying flow metrics using centroid coordinates such that a priori knowledge of the future elongation axis is not required.

Our experimental data suggest that average motility is not sufficient to predict morphogenetic output. Instead, tissue flows must be organized in space and maintained over time to generate a productive tissue-scale deformation. This interpretation is consistent with our previous publication demonstrating that PCP-dependent elongation is required to shape Bone Morphogenetic Protein and Wnt signaling domains for AP neural patterning (Fulton et al., 2020). However, DEP+ provides only one means of perturbing this pathway and may influence additional Dishevelled-dependent processes. It may also produce variable or incomplete inhibition and could affect development before explantation. Consequently, our current work supports a role for PCP-dependent coordination but do not demonstrate a uniquely PCP-specific active stress mechanism.

Our approach may also be useful for analyzing mammalian gastruloids and other embryo-like systems. Mechanical models of gastruloid elongation have shown that final shapes are consistent with convergence-extension cell movement generated by combinations of active cell crawling and differential adhesion (de Jong et al., 2024). More recent work has explored how cell state transitions, tissue surface properties and coherent polarity contribute to symmetry breaking and elongation in 3D aggregates. These studies support the importance of collective organization, but they do not imply that all embryo models elongate through the same cellular mechanism. Similar final shapes may arise from different active processes operating within distinct geometries and boundary conditions. Direct comparison between modeled and measured 3D velocity fields could help discriminate among these alternatives more effectively than morphology alone. In this respect, pescoids and gastruloids are valuable not because they reproduce every aspect of an intact embryo, but because they allow particular relationships among signaling, mechanics and geometry to be isolated.

This framework also opens up new avenues for comparative and evolutionary developmental analysis. Teleost embryos differ in yolk size, developmental rate, and their dependence on extraembryonic structures, while isolated blastoderms from several species can generate embryonic cell identities but frequently show abnormal tissue topology or incomplete axis formation (Bozhkova et al., 1994; Devillers, 1947; Kostomarova, 1969; Oppenheimer, 1947; Trinkaus, 1963; Tung & Tung, 1945). Recent work describes the yolk and YSL as providers of signaling, geometric and mechanical boundary conditions that support morphogenesis, rather than acting solely as nutritional structures (Concha & Reig, 2022). Applying matched volumetric measurements and physical models across species could therefore reveal whether similar tissue-scale flows are produced by conserved mechanisms or by lineage-specific combinations of cellular activity and extraembryonic mechanics. In lieu of proposing a universal mechanism for axial elongation, our work provides a strategy for investigating how developmental systems organize local activity into productive 3D flows and how changes in geometry and mechanical context contribute to the evolution of species-specific form.

Altogether, our *in silico* modeling and experimental characterization of 3D tissue flows show that, in the absence of a yolk, and therefore a mechanical environment that differs markedly from that of the intact embryo, a reduced set of active mechanical inputs is sufficient to generate coherent morphogenetic flows to create and/or stabilize the morphological axis of the pescoid.

## Materials and Methods

### Experimental model

Our research was conducted under the regulation of the Animals (Scientific Procedures) Act 1986 Amendment Regulation 2012, following ethical review by the University of Cambridge Animal Welfare and Ethical Review Body. Embryos were obtained and raised in E3 medium at 28□ as described in (Fulton et al., 2020). All pescoids were generated using the transgenic zebrafish line, H2B:GFP, which constitutively expresses nuclear GFP and was kindly provided by Bill Harris.

### *In vitro* culture of zebrafish whole-blastoderm explants

Zebrafish embryos were kept at 28□ and developmentally staged by morphological features and time post-fertilization (Kimmel et al., 1995). Pronase was used at 1 mg/mL for dechorionation. Once the embryos reach 256-cell stage, pescoids were obtained by removing the yolk using an eyelash knife. Eyelash knives were made as described in (Fulton et al., 2020). Explanted tissues of entire blastoderm were immediately transferred to Leibovitz’s L-15 Medium (ThermoFisher, 114150490, supplemented with 3% Fetal Bovine Serum (ThermoFisher, 10270106), and 3 μM Penicillin-Streptomycin (Sigma, P4333-100mL). Pescoids were kept in L-15 medium on glass dishes at 28□ until imaging.

### Embryo microinjection

For mosaic labelling of pescoids, 300 ng/μL of H2B:Cherry mRNA was microinjected into a single cell at the 32- to 64-cell stage in embryos constitutively expressing H2B:GFP. To inhibit PCP pathway activity, 300 ng/μL of DEP+ mRNA was microinjected at the one-cell stage, as described in (Fulton et al., 2020). Embryos were immediately incubated in E3 medium at 28□ until ready for dechorionation and dissection.

### Live imaging

We used the open-top Viventis LS2 microscope with dual-illumination and dual-views (Moos et al., 2024). Once rounded up, pescoids were dropped into medium-filled Teflon FEP wells (850 μm-wide per pocket; Leica Microsystems, 20533021) by capillary action using a P20 pipette. High-resolution images were acquired with 16X objectives for nuclear tracking and 3D PIV analyses. Temperature was internally controlled and maintained at 28□ throughout experiments.

### Image analysis

Dual light sheet views were fused using Viventis software and the TIFF images processed using the following custom pipeline in Napari (Sofroniew et al., 2026): images were first cropped, then compressed into the BigDataViewer HDF5 format (Pietzsch et al., 2015). 3D particle image velocity fields were calculated for consecutive timepoints in the data by batching the functions of QuickPIV (Pereyra et al., 2021). The input parameters were estimated from average nuclear diameter (particle size) and displacement (sub-regional displacement vectors); with voxel dimensions of 0.406 μm x 0.406 μm x 2 μm and PIV window size 40.

The resulting vector fields were registered using Kabsch registration to remove global transformations from the true flow of the cells (Kabsch, 1976, 1978). Pseudotracks were created by randomly seeding points into the first timepoint and linearly interpolating the neighboring vectors to determine the direction and magnitude of the pseudotrack vector over consecutive velocity fields. Accuracy of the pseudotracks were compared to manual tracking from sparse labels using the normalized dot product of the vectors to calculate their alignment. Radial alignment of the pseudotracks was calculated from the normalized dot product of a point and its velocity and position vectors. The position vector was calculated relative to the centroid of the points in the first timepoint when the pescoid is spherical. Our pipeline is available at https://github.com/DillanSaunders/ViventisAnalysis. Manual tracks were generated in Fiji using the tracking plugin, Mastodon (Girstmair et al., 2026; Schindelin et al., 2012).

### Computational registration of velocity fields for extracting morphogenetic flow

To separate true morphogenetic flows from rigid body motion, namely transition and rotation of the entire pescoid, we used the Kabsch algorithm (Kabsch, 1976, 1978; Supplementary Text Section 4). This procedure first generates a 3D point cloud with the positions of all PIV measured points to represent the pescoid at a given timepoint. Using the measured velocities at this timepoint, a second point cloud is then generated to represent the positions of those same points after a unit PIV time step. Then, using a singular value decomposition of the covariance matrix relating the two point clouds, the Kabsch algorithm computes the optimal rotation and translation that align the two point sets, thereby quantifying the rigid body motion of the pescoid. Finally, this rigid body motion is subtracted from the original PIV velocity field, resulting in a velocity field that corresponds to the morphogenetic flow and reflects only the internal movements and deformations within the tissue.

### Quantification, statistical analysis and data visualization

To assess local coordination of tissue flows, the nearest-neighbors in a 3D radius around a point were identified. Point and neighbor pseudotrack pairs were identified at the first analyzed timepoint and followed over time. Pairwise distances and alignment were then calculated at each timepoint, with alignment between neighbor pairs defined as the cosine similarity (normalized dot product of the two velocity vectors).

More than 7,000 pseudotracks were seeded and analyzed per pescoid on average. Median values were first calculated for individual pseudotracks or neighbor pairs within the specified time interval, then summarized at the pescoid level to avoid pseudo-replication. Treatment conditions were compared using two-sided permutation tests on pescoid-level means. Data were visualized using Matplotlib and Seaborn.

## Acknowledgements

This work was supported by funding from UK Research and Innovation (Biotechnology and Biological Sciences Research Council, grant BB/W003619/1 to TWH and BJS, and Wellcome Trust Discovery Award (225360_Z_22_Z) to BJS. ACY is supported by a Herchel Smith Postdoctoral Research Fellowship from the University of Cambridge. We thank members of the Steventon and Hiscock Labs, and Aberdeen Developmental Biology Group for their useful feedback throughout the project.

