## Supplementary text for "PCP-driven convergent flows break morphological symmetry in zebrafish embryonic explants"

### Theory supplement for PCP-driven convergent flows break morphological symmetry in zebrafish embryonic explants


#### 1 Active 3D fluid model of pescoid morphogenesis

Embryonic tissues are conventionally modelled as highly viscous fluids, where self-organizing cellular movements dictate large-scale tissue deformations [1, 2, 3, 4, 5, 6, 7, 8, 9, 10]. Extending this framework, we describe the flow patterns during morphological symmetry breaking in zebrafish pescoids, by modelling them as highly viscous active fluids in 3D. An arbitrary point within the pescoid is labelled as $\boldsymbol{x} = (x, y, z)$ and the corresponding velocity at that point is defined as $\boldsymbol{v} = (u, v, w)$. The behavior of the fluid is governed by the mass conservation and the force balance, the mass conservation equation being given by

$$\nabla \cdot \boldsymbol{v} = \partial_i v_i = \frac{Q}{\rho}, \tag{1}$$

where $\rho$ is the tissue density and $Q$ is the cell growth rate. The index $i = 1, 2, 3$ corresponds to $x, y, z$ respectively; $\partial_i = \frac{\partial}{\partial x_i}$ is the partial derivative with respect to spatial co-ordinates and we have used Einstein summation convention, where repeated indices imply summation over the index. The constitutive equation for the passive stress, $\boldsymbol{\sigma}^P$ with components $\sigma_{ij}^P$ in 3D is given by

$$\begin{aligned}
\boldsymbol{\sigma}^P &= -p\boldsymbol{I} + \mu \left( \nabla \boldsymbol{v} + \nabla \boldsymbol{v}^T - \frac{2}{3} (\nabla \cdot \boldsymbol{v}) \boldsymbol{I} \right), \\
\sigma_{ij}^P &= -p\delta_{ij} + \mu \left[ \left( \frac{\partial v_i}{\partial x_j} + \frac{\partial v_j}{\partial x_i} \right) - \frac{2}{3} \frac{\partial v_k}{\partial x_k} \delta_{ij} \right].
\end{aligned} \tag{2}$$

In addition to passive viscous forces, we account for active stresses arising from internal cellular forces generated by molecular motors and cytoskeletal rearrangements, which drive morphogenetic movements and tissue-scale deformations. Defining $\boldsymbol{\sigma}^A$ as the active stress tensor and having components $\sigma_{ij}^A$, the momentum conservation equation is given by

$$\rho \left( \frac{\partial \boldsymbol{v}}{\partial t} + \boldsymbol{v} \cdot \nabla \boldsymbol{v} \right) = \nabla \cdot \left( \boldsymbol{\sigma}^P + \boldsymbol{\sigma}^A \right) \tag{3}$$

For highly viscous fluids, since the inertial terms are negligible, the above equation reduces to the force balance equation,

$$\nabla \cdot \boldsymbol{\sigma} = \nabla \cdot \left( \boldsymbol{\sigma}^P + \boldsymbol{\sigma}^A \right) = \partial_i \left( \sigma_{ij}^P + \sigma_{ij}^A \right) = 0, \tag{4}$$

where $\boldsymbol{\sigma} = \boldsymbol{\sigma}^P + \boldsymbol{\sigma}^A$ is the total stress. We solve Eqs. (1) and (4), which govern the fluid dynamics in pescoids, using the finite element method (FEM). Specifically, we employ weak formulations to express the governing partial differential equations in integral form. In order to find out the weak form corresponding to the mass conservation equation, we multiply Eq. (1) by a scalar test function $q$ associated with the pressure $p$ and then integrate over the domain $\Omega$ to obtain

$$\int_{\Omega} (\nabla \cdot \boldsymbol{v}) \, q dx - \int_{\Omega} \frac{Q}{\rho} q dx = 0 \tag{5}$$

Further, we multiply Eq. (4) by the vector test function $\boldsymbol{v}^t$ which is associated with the velocity $\boldsymbol{v}$ and integrate over the domain $\Omega$ to obtain

$$\int_{\Omega} (\nabla \cdot \boldsymbol{\sigma}) \cdot \boldsymbol{v}^t \ dx = 0, \tag{6}$$

Now integrating Eq. (6) by-parts, we obtain

$$\int_{d\Omega} (\boldsymbol{\sigma} \cdot \boldsymbol{n}) \cdot \boldsymbol{v}^t \ ds - \int_{\Omega} \boldsymbol{\sigma} : (\nabla \boldsymbol{v}^t) dx = 0. \tag{7}$$

Here, $\boldsymbol{n}$ is the outward unit normal at the boundary. The quantity $\boldsymbol{t} = \boldsymbol{\sigma} \cdot \boldsymbol{n}$ is known as the traction or stress vector at the boundary defined by $d\Omega$, and is prescribed as a boundary condition. In the above equation, the colon symbol (:) represents the double contraction or the inner product between the second-order tensors (summed pairwise product of all elements) defined as

$$\boldsymbol{\sigma} : \nabla \boldsymbol{v}^t = \sum_{i=1}^{3} \sum_{j=1}^{3} \sigma_{ij} \frac{\partial {v^t}_i}{\partial x_j}. \tag{8}$$

Now, substituting the expression of $\boldsymbol{\sigma}^P$ from Eq. (2) into Eq. (7) we obtain,

$$\int_{d\Omega} \boldsymbol{v}^t \cdot (\boldsymbol{\sigma} \cdot \hat{\boldsymbol{n}}) ds - \int_{\Omega} \left[ -p\boldsymbol{I} + \mu \left( \nabla \boldsymbol{v} + \nabla \boldsymbol{v}^T - \frac{2}{3} (\nabla \cdot \boldsymbol{v}) \boldsymbol{I} \right) \right] : (\nabla \boldsymbol{v}^t) dx - \int_{\Omega} \boldsymbol{\sigma}^A : (\nabla \boldsymbol{v}^t) dx = 0 \tag{9}$$

In the above equation, the term contributing at the boundary is given by

$$B_t = \int_{d\Omega} \boldsymbol{v}^t (\boldsymbol{\sigma} \cdot \boldsymbol{n}) ds \tag{10}$$

At the boundary, the local normal forces balance and thus the Young-Laplace law implies

$$\boldsymbol{\sigma} \cdot \boldsymbol{n} = 2H\gamma \boldsymbol{n} \tag{11}$$

where $\gamma$ is the surface tension co-efficient and the mean curvature $H$ is given by

$$2H = -\nabla_S \cdot \boldsymbol{n} \tag{12}$$

In the above equation, $\nabla_S$ is the surface gradient operator defined as

$$\nabla_S = \nabla - \boldsymbol{n}(\boldsymbol{n} \cdot \nabla) \tag{13}$$

Now, using the surface divergence theorem [2, 11], we have

$$\int_{d\Omega} \nabla_S \cdot \boldsymbol{v}^t ds = \int_{d\Omega_C} \boldsymbol{v}^t \cdot \boldsymbol{m} dl - \int_{d\Omega} 2H \boldsymbol{v}^t \cdot \boldsymbol{n} ds \tag{14}$$

where $d\Omega_C$ is the boundary of the surface $d\Omega$ and $\boldsymbol{m}$ is a unit vector tangent to the surface $d\Omega$ and orthogonal to the curve $d\Omega_C$. Thus, from Eqs. (10)-(14), and assuming $\gamma$ is uniform, it follows that

$$B_t = -\int_{d\Omega} \gamma \nabla_S \cdot \boldsymbol{v}^t ds + \int_{d\Omega_C} \gamma \boldsymbol{v}^t \cdot \boldsymbol{m} dl \tag{15}$$

Here, $d\Omega_C$ is the three-phase contact line between the pescoid surface and the sample well pocket. We will later assume a no-slip (i.e., zero velocity) boundary condition for the small region of the pescoid that directly contacts the sample well. This implies that the velocity, and test function $\boldsymbol{v}^t$, vanishes on $d\Omega_C$, and therefore the contribution of the second integral to the boundary term is zero. Eqs. (5) and (9) along with the boundary conditions are then solved in COMSOL for a range of input variables.

### 2 Implementation of the weak forms in COMSOL

First, note that in COMSOL, we have $q = test(p)$. Thus, the weak form in COMSOL for the conservation of mass (Eq. (5)) is given by

$$W_1 = -\int_{\Omega} dx \left[E_1 + E_2\right] \tag{16}$$

where

$$E_1 = -(\nabla . \boldsymbol{v})q = -(ux + vy + wz) * test(p). \tag{17}$$

$$E_2 = \frac{Q}{\rho} q = \frac{Q}{\rho} * test(p) \tag{18}$$

Further, in COMSOL we also have

$$\boldsymbol{v}^t = \begin{pmatrix} test(u) \\ test(v) \\ test(w) \end{pmatrix}, \quad \nabla \boldsymbol{v} = \begin{pmatrix} ux & uy & uz \\ vx & vy & vz \\ wx & wy & wz \end{pmatrix} \quad and \quad \nabla \boldsymbol{v}^t = \begin{pmatrix} test(ux) & test(uy) & test(uz) \\ test(vx) & test(vy) & test(vz) \\ test(wx) & test(wy) & test(wz) \end{pmatrix}.$$

Then, the weak form corresponding to Eq. (9) is

$$W_2 = -\int_{\Omega} dx \left[E_p + \tilde{E_1} + \tilde{E_2} + \tilde{E_3} + E_A\right] \tag{19}$$

where, the terms contributing to the above equation are given by

$$E_p = -p\boldsymbol{I} : (\nabla \boldsymbol{v}^t) = -p * (test(ux) + test(vy) + test(wz)) \tag{20}$$

$$\begin{aligned} \tilde{E_1} = \mu * [&ux * test(ux) + uy * test(uy) + uz * test(uz) + vx * test(vx) + vy * test(vy) + vz * test(vz) \\ &+ wx * test(wx) + wy * test(wy) + wz * test(wz)], \end{aligned} \tag{21}$$

$$\begin{aligned} \tilde{E_2} = \mu * [&ux * test(ux) + vx * test(uy) + wx * test(uz) + uy * test(vx) + vy * test(vy) + wy * test(vz) \\ &+ uz * test(wx) + vz * test(wy) + wz * test(wz)] \end{aligned} \tag{22}$$

$$\tilde{E_3} = -\frac{2}{3} \left[\mu(\nabla \cdot \boldsymbol{v})\boldsymbol{I}\right] : (\nabla \boldsymbol{v}^t) = -\frac{2\mu * Q}{3\rho} \left[test(ux) + test(vy) + test(wz)\right] \tag{23}$$

Finally, the weak term contribution related to the active stress is given by

$$E_A = \boldsymbol{\sigma}^A : (\nabla \boldsymbol{v}^t) \quad ; \text{ this term will depend on how we define the active stress, } \boldsymbol{\sigma}^A \tag{24}$$

Note that the term $E_A$ contributing in Eq. (19) depends upon the explicit form of $\boldsymbol{\sigma}^A$. In the next section, we will describe how we choose the spatial dependence of $\boldsymbol{\sigma}^A$ to capture the specific pattern of active stresses that we hypothesize to be regulated by the PCP pathway in the pescoid. The boundary condition due to surface tension involves the tangential derivatives (see Eq. (15)) and is given by a weak contribution $B_w$ at the boundary, which in COMSOL can be written as

$$B_w = -\gamma * \left[test(uTx) + test(vTy) + test(wTz)\right], \tag{25}$$

where the components of the tangential gradient of the test function $\boldsymbol{v}^t$ are defined as

$$\begin{aligned} test(uTx) &= test(ux) - nx * (nx * test(ux) + ny * test(uy) + nz * test(uz)) \\ test(vTy) &= test(vy) - ny * (nx * test(vx) + ny * test(vy) + nz * test(vz)) \\ test(wTz) &= test(wz) - nz * (nx * test(wx) + ny * test(wy) + nz * test(wz)) \end{aligned} \tag{26}$$

$nx, ny, nz$ being the components of the outward unit normal vector.

### 3 Spatial profiles of active stress and pescoid tissue geometry

In general, we consider the active stress tensors of the form,

$$\boldsymbol{\sigma}^A = g(x, y, z) \begin{pmatrix} e_1 & 0 & 0 \\ 0 & e_2 & 0 \\ 0 & 0 & e_3 \end{pmatrix}, \tag{27}$$

where $e_1$, $e_2$ and $e_3$ represent the orientation parameters and each of which can have values either $-1, 0, 1$. The spatial variation of $g(x, y, z)$ is motivated by the hypothesis that active stress is generated at the nodal tip, prior to the tissue elongation. Therefore, we define the active stress distribution $g(x, y, z)$ as an isotropic gaussian function of the form

$$g(x, y, z) = G e^{-\frac{(x-x_b)^2}{da^2} - \frac{(y-y_b)^2}{da^2} - \frac{(z-z_b)^2}{da^2}}. \tag{28}$$

Here $G$ is the maximum value of $g(x, y, z)$, which is localized around the nodal tip and defined to be at $(x_b, y_b, z_b) = (0, 0, a)$, where $a$ is the radius of the pescoid. The dimensionless localization parameter controlling the spatial extent of the Gaussian active stress distribution, $d$, is chosen between 0.1 and 0.3. This corresponds to Gaussian widths ($\lambda = a\sqrt{d}$) of approximately 50–100 $\mu$m for a pescoid of radius 200 $\mu$m.

The active force given by $\boldsymbol{F}_A = \nabla \cdot \boldsymbol{\sigma}^A$ has the $x$, $y$ and $z$-components:

$$F_x = e_1 \frac{\partial g(x, y, z)}{\partial x}, \quad F_y = e_2 \frac{\partial g(x, y, z)}{\partial y}, \quad F_z = e_3 \frac{\partial g(x, y, z)}{\partial z} \tag{29}$$

Thus, from Eq. (24), it follows that the weak contribution for the active stress can be written in COMSOL as

$$E_A = e_1 * g(x, y, z) * test(ux) + e_2 * g(x, y, z) * test(vy) + e_3 * g(x, y, z) * test(wz) \tag{30}$$

The weak formulation corresponding to the momentum conservation equation is, therefore, given by

$$W_2 = -\int_{\Omega} dx \left[ E_p + \tilde{E}_1 + \tilde{E}_2 + \tilde{E}_3 + E_A \right] \tag{31}$$

where, the terms contributing to the above equation are given by

$$E_p = -p * (test(ux) + test(vy) + test(wz)), \tag{32}$$

$$\begin{aligned} \tilde{E}_1 = \mu * [&ux * test(ux) + uy * test(uy) + uz * test(uz) + vx * test(vx) + vy * test(vy) + vz * test(vz) \\ &+ wx * test(wx) + wy * test(wy) + wz * test(wz)], \end{aligned} \tag{33}$$

$$\begin{aligned} \tilde{E}_2 = \mu * [&ux * test(ux) + vx * test(uy) + wx * test(uz) + uy * test(vx) + vy * test(vy) + wy * test(vz) \\ &+ uz * test(wx) + vz * test(wy) + wz * test(wz)], \end{aligned} \tag{34}$$

and

$$\tilde{E}_3 = -\frac{2}{3} \left[ \mu (\nabla \cdot \boldsymbol{v}) \boldsymbol{I} \right] : (\nabla \boldsymbol{v}^t) = -\frac{2\mu * Q}{3\rho} \left[ test(ux) + test(vy) + test(wz) \right]. \tag{35}$$

Without loss of generality, let us consider that the contractile active force generated by PCP acts in the $xy$ plane perpendicular to the direction of elongation. Thus, the weak term contribution related to the active stress is given by

$$E_A = \boldsymbol{\sigma}^A : (\nabla \boldsymbol{v}^t) = e_1 * g(x, y, z) * test(ux) + e_2 * g(x, y, z) * test(vy), \tag{36}$$

where $e_1 = e_2 = 1$ and $e_3 = 0$ .

We approximate the initial geometry of the pescoid as a 3D spherical surface together with a small region of contact with a flat surface corresponding to where the pescoid touches the sample well pocket (supplementary Figure 1; the curved surface is denoted by $S_1$ and the small flat contact surface by

$S_2$). On the surface $S_1$, we incorporate surface tension by adopting a Young-Laplace surface tension boundary condition. Without an appropriate boundary condition on $S_2$, the problem is not well-posed: if $\boldsymbol{v}(\boldsymbol{x})$ is a solution of Eq. (1) and Eq. (4), then $\tilde{\boldsymbol{v}}(\boldsymbol{x}) = \boldsymbol{v}(\boldsymbol{x}) + \boldsymbol{c} + \boldsymbol{\omega} \times \boldsymbol{x}$ is also a solution, for any constant translation velocity $\boldsymbol{c}$ and angular velocity $\boldsymbol{\omega}$. Therefore, we require an additional constraint via the boundary condition to remove these rigid-body modes. Whilst the actual interaction between the pescoid and the surface it sits on may be complex and involve multiple processes (e.g., adhesion), we found that a simple assumption for this interaction (i.e., that cells adhere strongly to the well and therefore do not move) gives a no-slip condition ( $\boldsymbol{v} = \mathbf{0}$ on $S_2$) that is sufficient to render the problem well-posed. Whilst this assumption may not be entirely realistic, we note that this condition only applies to a small contact region at the base of the pescoid, so that it constrains the flow as little as possible, and we position the elongating tip away from this contact region such that the relevant flow would not be impacted by the specific no-slip assumption. We confirmed this by varying the location of the elongating tip relative to $S_2$, and find that the properties of the flow near the tip are insensitive to the $S_2$ boundary condition.

### 4 Kabsch Algorithm

We have used a particle image velocimetry (PIV) method in 3D to obtain the velocity fields within the pescoid. However, pescoids undergo rigid body motions, such as translation and rotation, during the course of imaging. Thus, in addition to the morphogenetic processes, the PIV velocity fields also contain contribution from these rigid body motions. Therefore, we use Kabsch algorithm [12, 13] to computationally measure the rigid body motions and subtract them from the velocity fields obtained from PIV to compute the true morphogenetic flow fields. In order to implement the Kabsch algorithm, we define a point cloud $P = \{x_1, x_2, x_3, \cdots x_N\}$, which is the set of all the $N$ points in the PIV data of the pescoid. If $V = \{v_1, v_2, v_3, \cdots v_N\}$ is the set of the instantaneous velocities at those points, then one can define another point cloud $Q = \{x_1 + v_1\Delta t, x_2 + v_2\Delta t, x_3 + v_3\Delta t, \cdots x_N + v_N\Delta t\}$, $\Delta t$ being the time step used in the PIV analysis. The centroids for the point sets $P$ and $Q$ are then given by

$$C_P = \frac{1}{N} \sum_{i=1}^{N} x_i \quad \text{and} \quad C_Q = \frac{1}{N} \sum_{i=1}^{N} (x_i + v_i \Delta t) \tag{37}$$

The covariance matrix, $H$ is then computed after subtracting the centroids from each points. This is given by

$$H = \sum_{i=1}^{N} (x_i - C_P) (x_i + v_i \Delta t - C_Q)^T \tag{38}$$

The Kabsch algorithm then involves using matrix factorization to perform a singular value decomposition (SVD) of $H$ into three components:

$$H = USV^T \tag{39}$$

where $U$ and $V$ are orthogonal matrices and $S$ is a diagonal matrix of singular values. The optimal rotational matrix $R$ and the translation vector $t$ are then given by

$$R = VU^T \quad \text{and} \quad t = C_Q - RC_P \tag{40}$$

Then, the rigid body component $v_{rigid}$ of the velocity field at the point $x_i$ is given by

$$v_{rigid,i} = \frac{Rx_i + t - x_i}{\Delta t} \tag{41}$$

and the morphogenetic flow component $v_{flow}$ is thus given by

$$v_{flow,i} = v_i - v_{rigid,i} \tag{42}$$
