## Supplementary figures and images for "PCP-driven convergent flows break morphological symmetry in zebrafish embryonic explants"

### movie 1

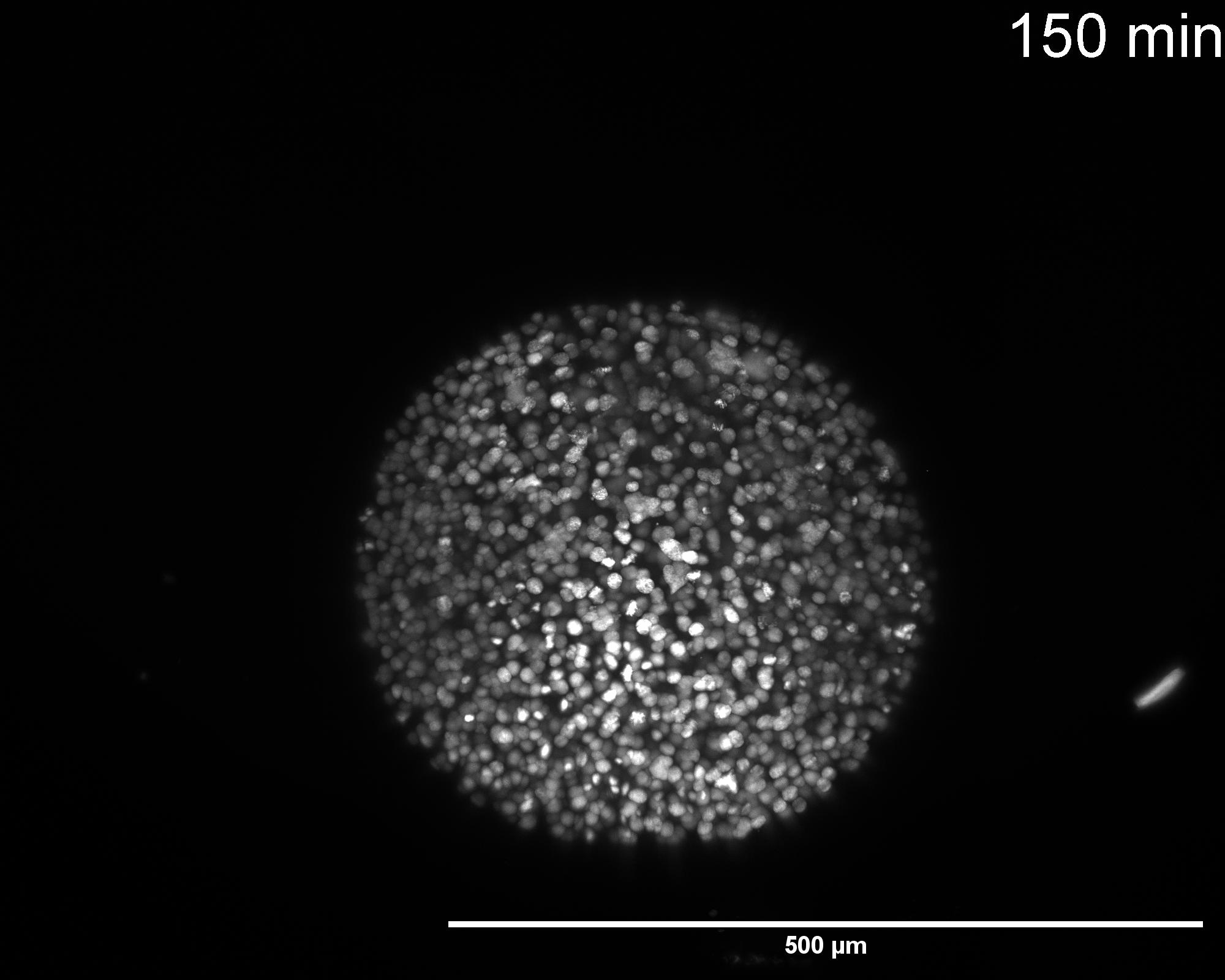

### movie 2

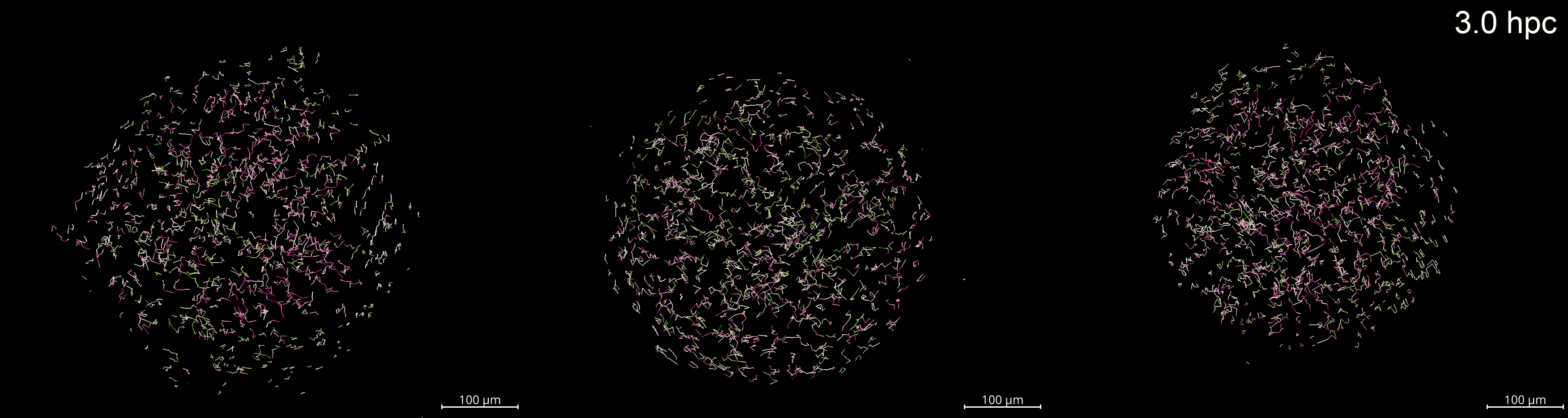

### movie 3

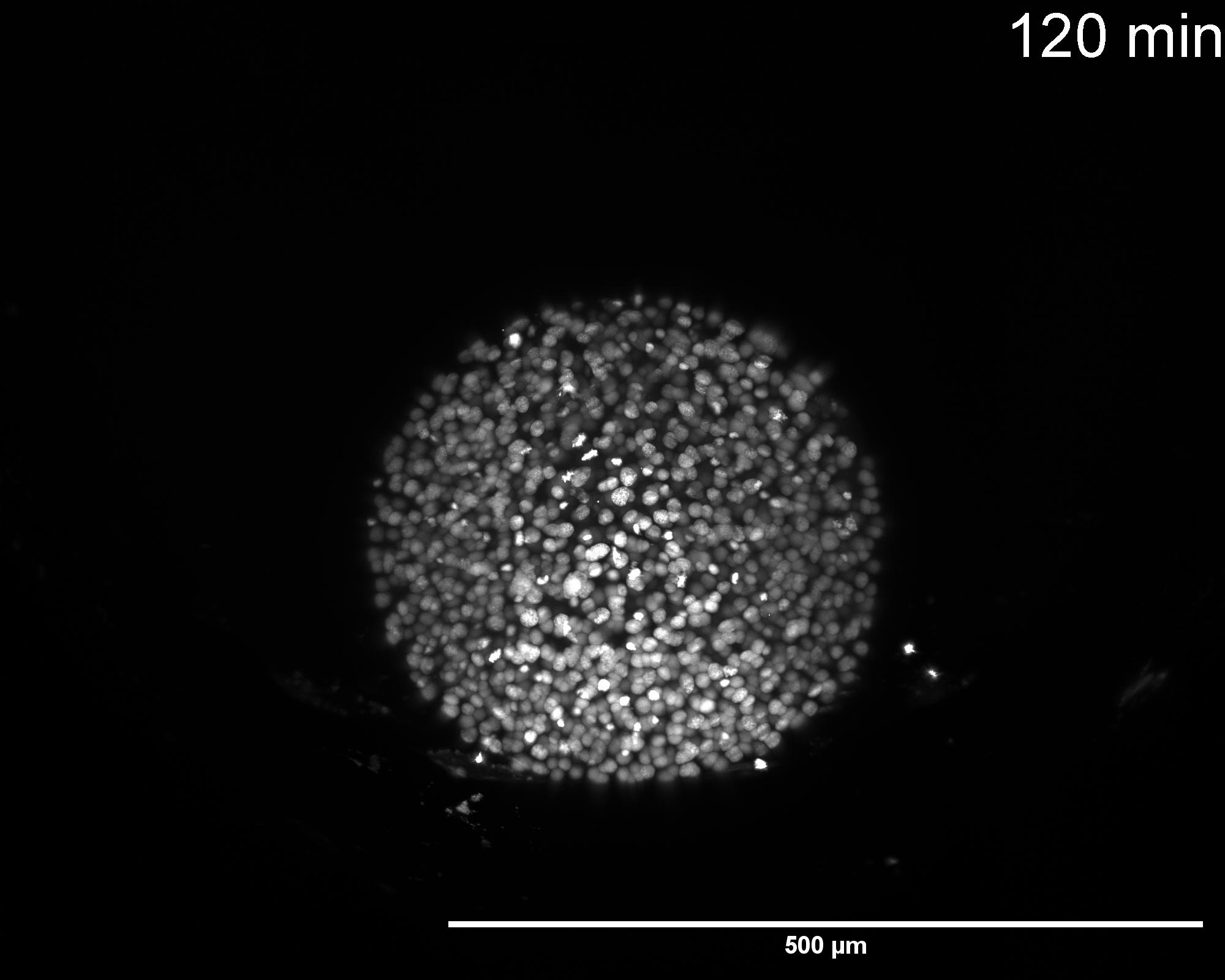

### movie 4

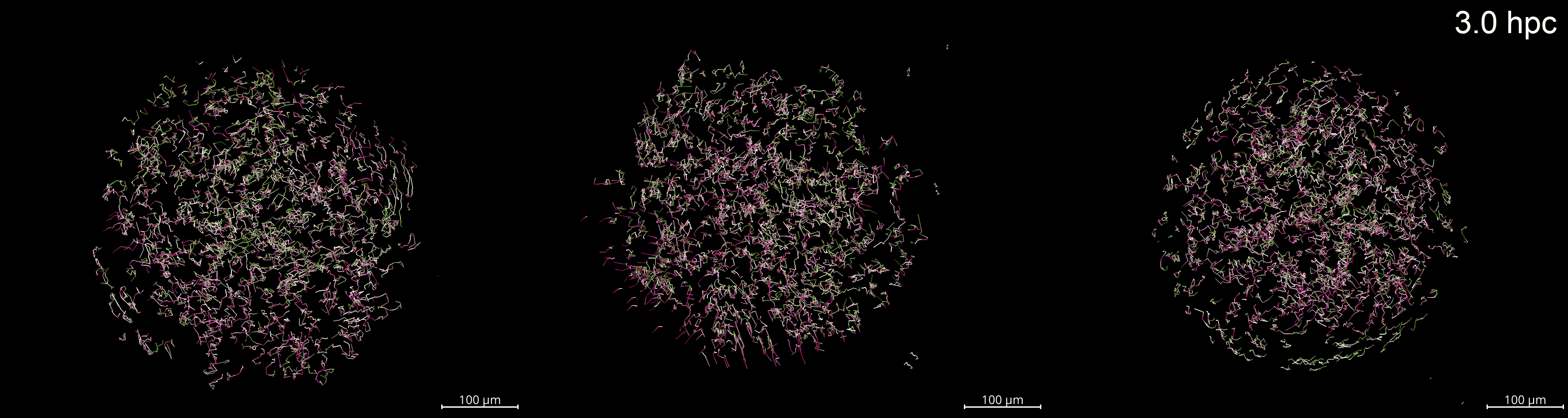

### supplementary movie 1

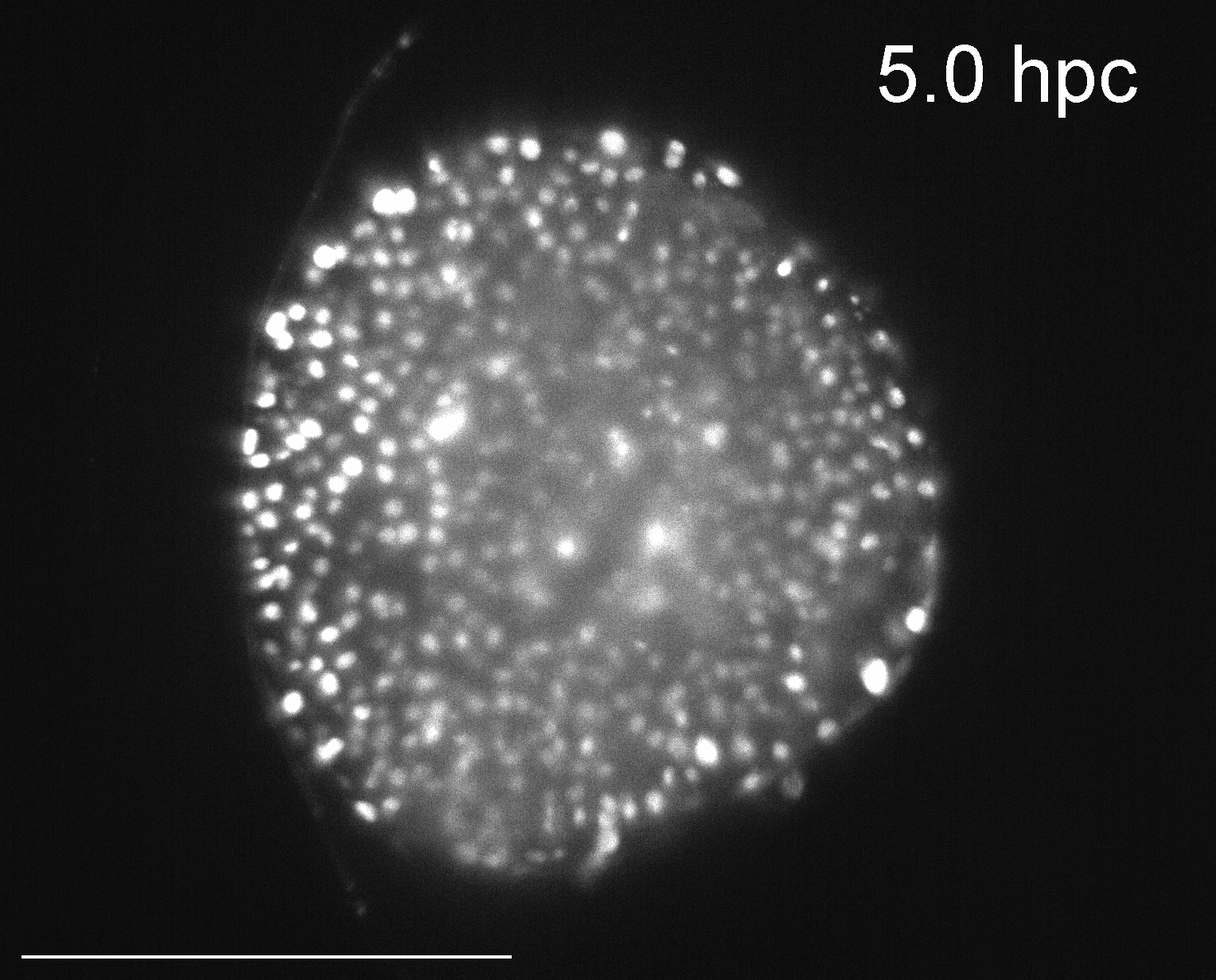
